# Genome size predicts biological invasion success and impacts in the reptile-bird tetrapod lineage

**DOI:** 10.64898/2026.12.18.775106

**Authors:** Anna Miall, Thomas W. Bodey, Ross N. Cuthbert, Daniel Pincheria-Donoso

## Abstract

The planetary-scale spread of biological invasions ranks among the major human-induced threats to environmental and socio-economic stability. Therefore, elucidating the profile of established non-native populations (biological invasions) with the potential to inflict impacts has become a pressing priority in scientific, social and political agendas. Traditionally, these ‘invasive profiles’ have been based on phenotypic traits. However, although genome size variation is predicted to influence the potential of species to rapidly adjust to new environments, its role in influencing invasion potential remains fundamentally neglected across animals. Here, we implement the first global-scale, tetrapod-wide (spanning >2,900 species) test of the hypothesis that genome size drives invasions and their resulting impacts (establishment success, ecological and economic impact occurrence). Our results reveal that large genome size is associated with an increase in the likelihood of establishment success and with a decreasing ecological impact occurrence in the reptile-bird lineage. No such effects were observed among amphibians or mammals. The incorporation of genome size into trait profiling exhibits the potential to improve the effectiveness of predicting future biological invasions and encourages further utilisation of genomic traits within horizon-scanning and species profiling tools.

## Introduction

The likelihood of establishment and impact potential of invasive non-native species (INNS) has recurrently been associated with the demographic viability that traits confer to populations upon introduction into regions outside their native environments (Allen et al., 2017, Cuthbert et al., 2025, Phillips, 2025). Therefore, species surpassing the different stages of invasion are predicted to share a range of functional (i.e., fitness-relevant) features that facilitate rapid adaptation — through both genetic and phenotypically plastic trait adjustment — to overcome the challenges of new environmental conditions (Capellini et al., 2015, Le Roux, 2021, Bodey et al., 2025, Cuthbert et al., 2025). Identifying the features within the profile of successful invasions offers a promising avenue to advance capabilities to forecast future invasions and develop mechanistic management plans to mitigate further establishments and impacts (Van Kleunen et al., 2010).

Traditionally, most research has focused on the identification of phenotypic traits to articulate ‘invasive profiles’ —combinations of features common to invasive species— which have revealed positive and negative influences of traits among invasion stages and taxa (Kumschick et al., 2013, Catford et al., 2019). For example, INNS establishment success is greater in reptiles, amphibians and mammals with higher reproductive outputs; though the predicted effect of body size has revealed conflicting evidence across lineages, with larger body sizes increasing establishment success for birds and decreasing establishment success for amphibians (Blackburn et al., 2009, Capellini et al., 2015, Allen et al., 2017). INNS spread is associated with greater fecundity in mammalian (litter size and frequency) and amphibian (early maturation) species, while being negatively associated with reptilian reproductive lifespans (Capellini et al., 2015, Allen et al., 2017). However, although the use of phenotypic traits to profile biological invasions has led to significance advances in the development of capabilities to both forecast and interpret the impacts of their introductions, genetic profiling remains largely neglected.

Genome size variation in particular — the total amount of haploid chromosome DNA within a genome— has been shown to influence the likelihood of species to adapt to their environments. The ‘Large Genome Constraint Hypothesis’ (LGCH) predicts adverse consequences due to the increased energy demands of larger genomes (Knight, 2005); these include heightened extinction rates and restricted trait variation, as well as reduced phenotypic plasticity, growth and developmental rates (Pagel and Johnstone, 1992, Vinogradov, 2003, Gregory, 2005, Knight et al., 2005, Kraaijeveld, 2010, Arnqvist et al., 2015, Issei et al., 2017, Faizullah et al., 2021, Soto Gomez et al., 2024). Extremely large genome sizes, such as those exhibited by salamanders, are suggested to limit ecological diversification and theoretically ‘entrap’ a species within a niche (Lertzman-Lepofsky et al., 2019). Therefore, we propose the hypothesis that variation in genome size influences variation in the likelihood of establishment and subsequent impacts of invasive species (Grime and Mowforth, 1982, Bennett, 1987, Knight et al., 2005, García-Fernández et al., 2012, Díez et al., 2013). Recent invasion success investigations have established the validity of perusing a genomic approach (Kołodziejczyk et al., 2025). Pre-existing investigations are, however, so far limited to plants (Gregory, 2001, Greilhuber et al., 2013); whereby small-genome plants are associated with greater plasticity in environmental tolerances (Pyšek et al., 2018), faster growth rate (Lavergne et al., 2010), earlier reproduction and higher seed production (Cang et al., 2024). Whether genome size informs invasion dynamics in other high-profile invasive groups, particularly vertebrate animals, remains a pervasive gap.

Here, we implement the first global-scale, tetrapod-wide study addressing the LGCH hypothesis applied to biological invasions that genome size influences the likelihood of INNS establishment and impact. These vertebrates offer a unique opportunity to address the LGCH given the vast amount of data available for thousands of species, including vast genome and invasion data. Additionally, tetrapods are ubiquitous INNS and span a wide range of variation in success and impacts. Based on invasion and genome data, sourced from the Reptilia, Amphibia, Mammalia and Aves (RAMA) database (Miall et al., 2026), we address whether genome size negatively influences a species’ adaptability and plasticity, and thus propensity for invasion success and impact. We predict large-genome species are less likely to (i) become established, (ii) have negative ecological and, (iii) economic impacts.

## Results

Our phylogenetic analyses reveal that variation in genome size (c-value) significantly predicts establishment success and impact occurrences across and among tetrapod lineages with directional variation (Table 1).

**Table 1.** Outputs of the phylogenetically controlled linear models, including the model response variable, phylogenetic signal (Alpha), analysis level (all Reptilia, Amphibia, Mammalia and Aves database species, class, thermoregulation strategy, egg type, and salamander status) and model coefficients (estimates, standard error, z values, and p-values). Non-linear models provide both linear (x) and non-linear (x^2^) coefficients.

| **Model response** | **Analysis level** | **Alpha value** | **Sub-species grouping** | **Model outputs** |  |  |  |
|  |  |  |  | Estimate | Standard Error | z value | p value |
|---|---|---|---|---|---|---|---|
| Establishment success | All RAMA | 0.05 | **Overall (x)** | **1.14** | **0.31** | **3.72** | **<0.01** |
|  |  |  | **Overall (x<sup>2</sup>)** | **-0.36** | **0.09** | **-4.06** | **<0.01** |
|  | *Class* | 0.04 | Amphibia | 0.02 | 0.11 | 0.18 | 0.86 |
|  |  |  | **Aves** | **1.57** | **0.47** | **3.32** | **<0.01** |
|  |  |  | Mammalia | -0.06 | 0.22 | -0.3 | 0.77 |
|  |  |  | **Reptilia** | **1.49** | **0.23** | **6.38** | **<0.01** |
|  | Thermo-regulation | 0.04 | Ectotherms (x) | 0.39 | 0.28 | 1.4 | 0.16 |
|  |  |  | **Ectotherms (x<sup>2</sup>)** | **-0.16** | **0.08** | **-2.06** | **0.04** |
|  |  |  | Endotherms (x) | -0.3 | 0.42 | -0.71 | 0.48 |
|  |  |  | Endotherms (x<sup>2</sup>) | -0.16 | 0.33 | -0.49 | 0.63 |
|  | Egg type | 0.05 | **Amniote** | **0.63** | **0.2** | **3.24** | **<0.01** |
|  |  |  | **Anamniote** | **-0.66** | **0.17** | **-3.9** | **<0.01** |
|  | Salamander status | 0.15 | Salamander (x) | -0.38 | 0.94 | -0.4 | 0.69 |
|  |  |  | Salamander (x<sup>2</sup>) | -1.64 | 1.06 | -1.55 | 0.12 |
|  |  |  | Non-salamander (x) | 0.83 | 0.44 | 1.9 | 0.06 |
|  |  |  | Non-salamander (x<sup>2</sup>) | 0.08 | 0.32 | 0.25 | 0.8 |
|  | All RAMA | 0.15 | **Overall (x)** | **1.04** | **0.41** | **2.53** | **0.01** |
| Ecological impact occurrence |  |  | Overall (x<sup>2</sup>) | -0.22 | 0.13 | -1.72 | 0.08 |
|  | *Class* | 0.15 | Amphibia | 0.18 | 0.17 | 1.06 | 0.29 |
|  |  |  | **Aves** | **-2.31** | **1.11** | **-2.08** | **0.04** |
|  |  |  | Mammalia | 0.02 | 0.26 | 0.06 | 0.95 |
|  |  |  | **Reptilia** | **-1.79** | **0.59** | **-3.06** | **<0.01** |
|  | Thermo-regulation | 0.15 | Ectotherms | 0.32 | 0.17 | 1.93 | 0.05 |
|  |  |  | Ectotherms | 0.44 | 0.25 | 1.8 | 0.07 |
|  | Egg type | 0.15 | Amniote (x) | -1.35 | 1.04 | -1.3 | 0.19 |
|  |  |  | Amniote (x<sup>2</sup>) | 1.33 | 0.72 | 1.85 | 0.06 |
|  |  |  | **Anamniote (x)** | **2.98** | **0.96** | **3.11** | **<0.01** |
|  |  |  | **Anamniote (x<sup>2</sup>)** | **-1.78** | **0.7** | **-2.54** | **<0.01** |
|  | Salamander status | 0.15 | Salamander | -0.48 | 0.26 | -1.83 | <0.07 |
|  |  |  | **Non-salamander** | **0.69** | **0.23** | **-2.98** | **<0.01** |
| Economic impact occurrence | All RAMA | 0.15 | **Overall (x)** | **3.07** | **1** | **3.08** | **<0.01** |
|  |  |  | **Overall (x<sup>2</sup>)** | **-1.12** | **0.49** | **-2.27** | **0.02** |
|  | *Class* | 0.04 | Amphibia | -0.07 | 0.34 | -0.21 | 0.83 |
|  |  |  | Aves | 0.01 | 1.51 | 0.01 | 1 |
|  |  |  | **Mammalia** | **1.46** | **0.41** | **3.59** | **<0.01** |
|  |  |  | Reptilia | 0.04 | 0.69 | 0.05 | 0.96 |
|  | Thermo-regulation | 0.02 | Ectotherms | <0.01 | 0.36 | 0.02 | 0.98 |
|  |  |  | **Endotherms** | **1.52** | **0.38** | **3.96** | **<0.01** |
|  | Egg type | 0.02 | Amniote (x) | 1 | 1.38 | 0.72 | 0.47 |
|  |  |  | Amniote (x<sup>2</sup>) | 0.39 | 0.87 | 0.45 | 0.66 |
|  |  |  | Anamniote (x) | 0.3 | 1.31 | 0.23 | 0.82 |
|  |  |  | Anamniote (x<sup>2</sup>) | -0.81 | 0.87 | -0.93 | 0.35 |

### 2.1 Establishment Success

Our analyses show a significant, positive linear and negative quadratic effect of genome size across the four tetrapod lineages, with a peak of 25% probability of establishment occurring between the median genome sizes 1 and 12.18 (c-value) (Table 1 and Fig. 1); however, models evidenced the presence of a unimodal relationship between genome size and establishment success, with probabilities declining after this peak. Genome size linearly significantly increases non-native establishment success for avian and reptilian species (Table 1 and Fig. 1). Considering thermoregulation status, a unimodal genome size effect was revealed between ectotherm species and establishment success. We also found evidence for directional effects of genome size on egg type, with a significant linear positive association in non-native amniote species, but a negative linear association in non-native anamniote (amphibian) species (Table 1 and Fig. 1). Neither non-salamanders nor very large genome size amphibians (salamanders) were significantly associated with successful establishment (Table 1).

**Figure 1.**
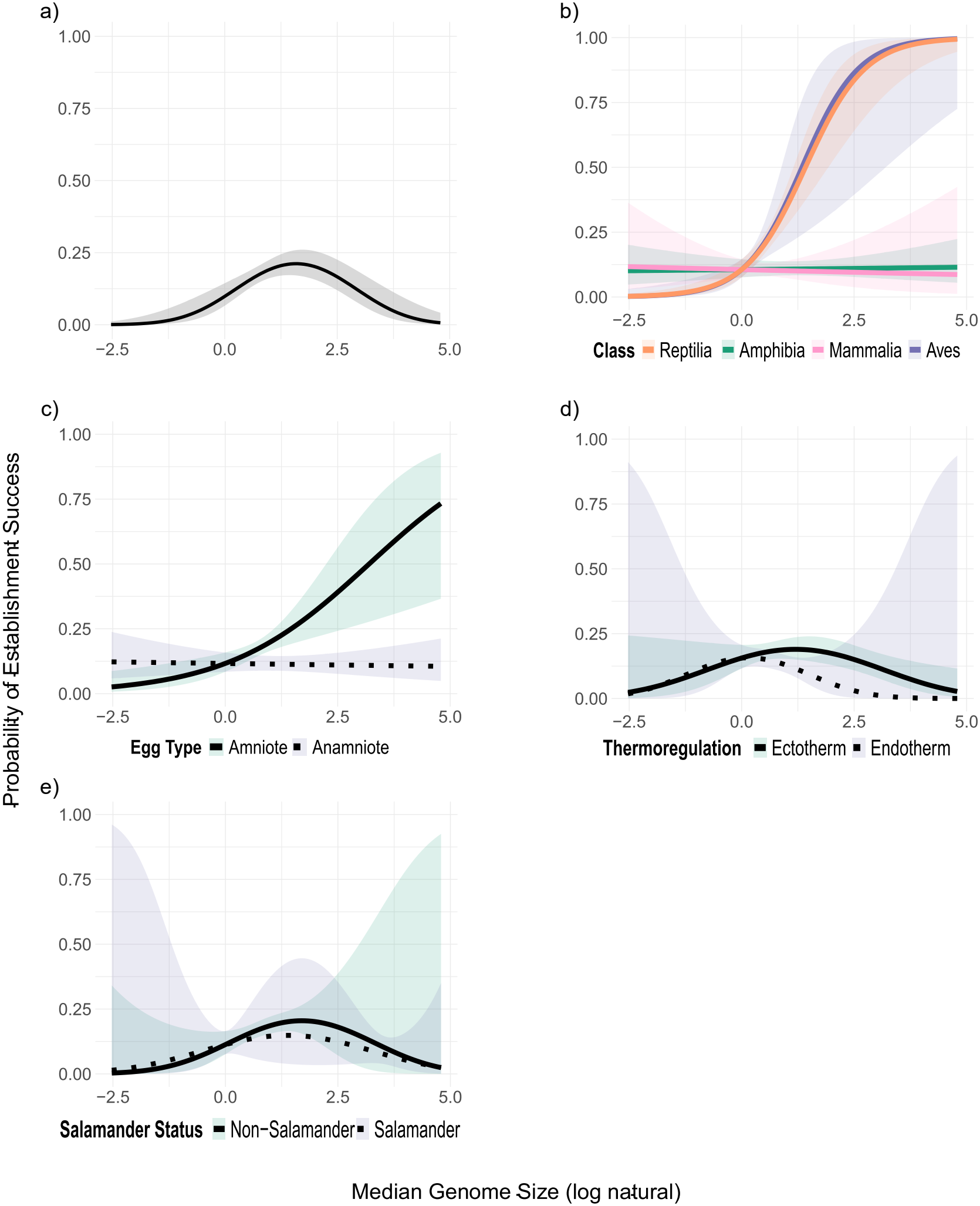
Probability of establishment success against genome size of non-native tetrapods. Model coefficient prediction plots for probability of establishment success against median genome size (natural logarithm, c-value) for a) all species in the Reptilia, Amphibia, Mammalia and Aves database, b) among taxonomic classes (Reptilia, Amphibia, Mammalia and Aves), c) egg type (Amniote and Anamniote), d) thermoregulation (Endotherm and Ectotherm), and e) salamander status (Salamander and Non-Salamander). Linear and non-linear terms were dependent on the model fit, based on AIC.

### 2.2 Ecological and economic impacts

Across taxonomic classes, median genome size and ecological impact occurrence have negative associations with avian and reptilian species whilst no significant effects for mammalian or amphibian species were present (Table 1 and Fig. 2). Neither of the thermoregulatory mechanisms were found to be associated with an INNS ecological impact occurrence (Table 1). Genome size of anamniote species exhibited a unimodal relationship with ecological impact probability. Our results show that non-salamander species are positively, linearly correlated with ecological impact occurrences; whereas, not for salamander species (Table 1 and Fig. 2).

**Figure 2.**
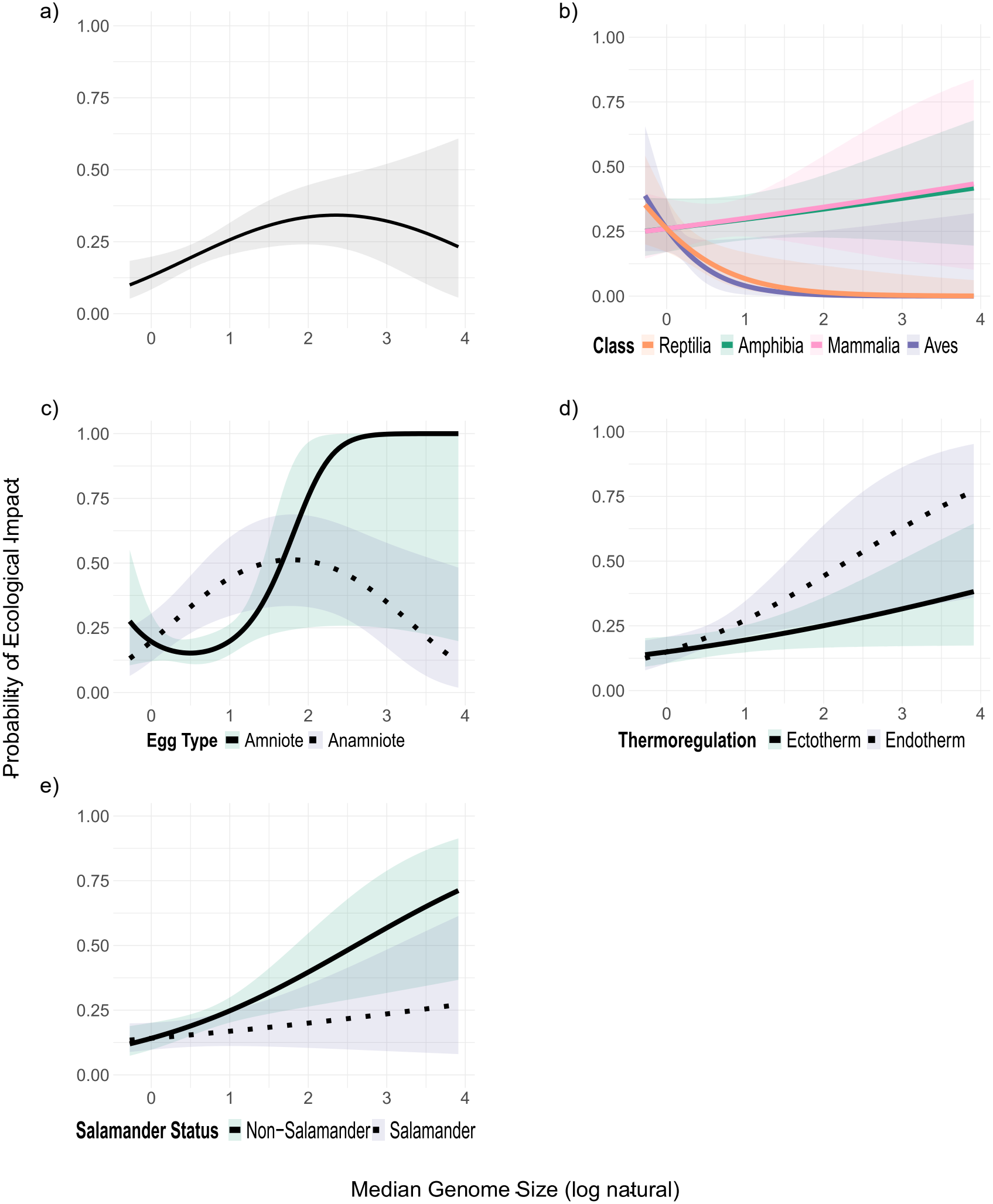
Probability of ecological impact occurrence against genome size of invasive non-native tetrapods. Model coefficient prediction plots for probability of ecological impact occurrence against median genome size) for a) all species in the Reptilia, Amphibia, Mammalia and Aves database, b) among taxonomic classes (Reptilia, Amphibia, Mammalia and Aves), c) egg type (Amniote and Anamniote), d) thermoregulation (Endotherm and Ectotherm), and e) salamander status (Salamander and Non-Salamander). Linear and non-linear terms were dependent on the model fit, based on AIC.

For economic impact, we found a significant unimodal overall impact of genome size on economic impact occurrence with a peak of.20% probability between the genome sizes (median log natural) of 0 to 2.5 (Table 1 and Fig. 3). Positive, significant linear associations were present between the probability of documented economic impact occurrence and genome size for mammals and endotherms (Table 1 and Fig. 3). Egg type revealed no significant relationships for economic impact occurrence (Table 1 and Fig. 3). No salamanders were documented to have economic impacts, and thus this analysis was not possible to implement.

**Figure 3.**
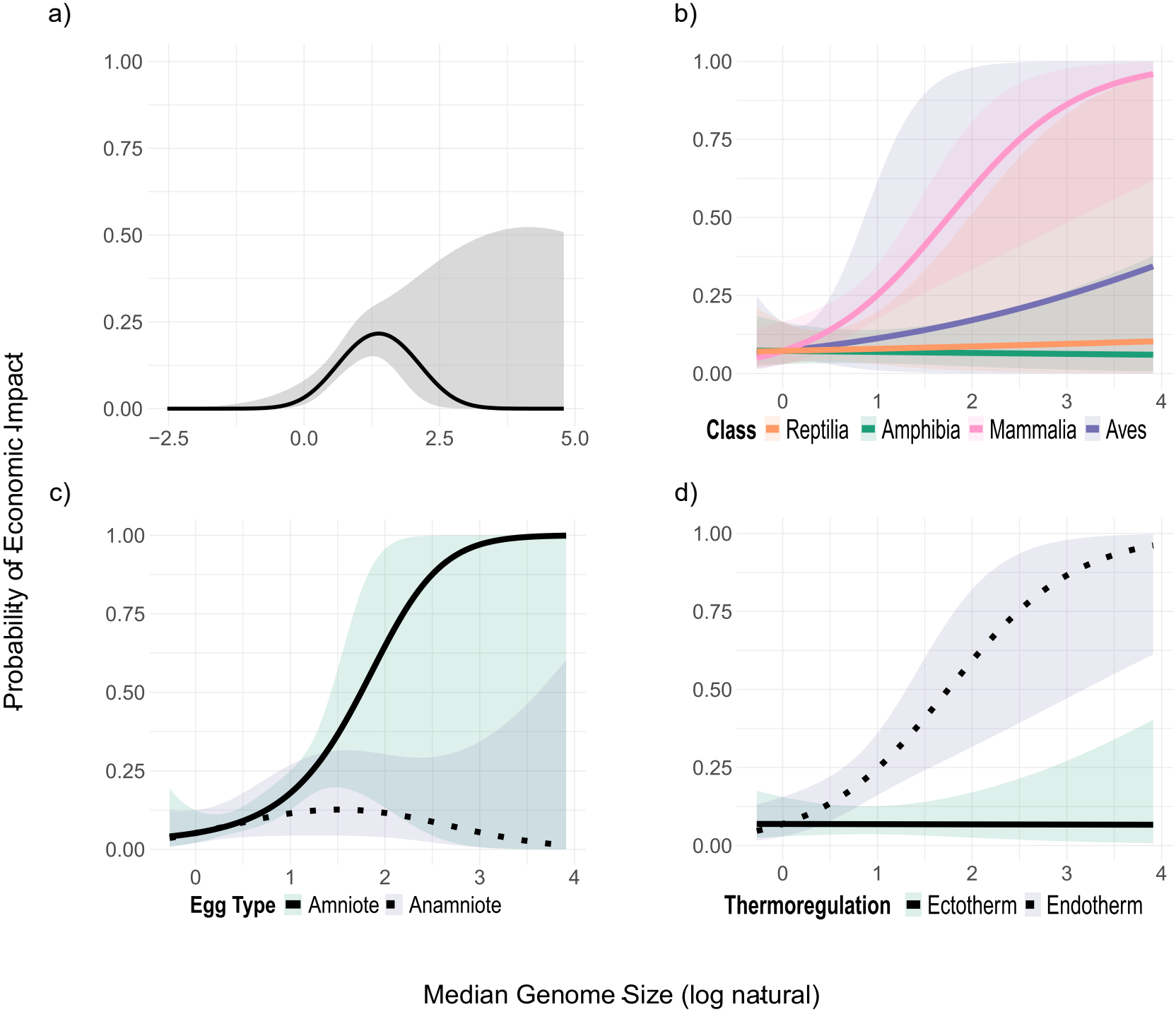
Probability of economic impact occurrence against genome size of invasive non-native tetrapods. Model coefficient prediction plots for probability of ecological impact occurrence against median genome size (natural logarithm, c-value) for a) all species in the Reptilia, Amphibia, Mammalia and Aves database, b) among taxonomic classes (Reptilia, Amphibia, Mammalia and Aves), c) egg type (Amniote and Anamniote), and d) thermoregulation (Endotherm and Ectotherm). Linear and non-linear terms were dependent on the model fit, based on AIC.

## 3. Discussion

We provide the first tetrapod-wide analysis addressing the hypothesis that variation in genome size influences the probability of invasion success and their resulting impacts. Our findings reveal a significant positive association between genome sizes and the likelihood for establishment success, and a negative relationship for ecological impacts across birds and reptiles, but such effect is not observed among invasive amphibians and mammals(Catford et al., 2019). The negative ecological associations support our hypothesis and can be explained by the premise of the LCGH, where a large genome is considered a restriction to evolutionary fitness (Knight, 2005). However, in contrast to the LGCH and our predictions, large-genomes were found to be advantageous to an extent across each invasion stage and impact over the species groupings (see Table 1 and Fig. 1-3) (Knight, 2005). The patterns behind our findings suggest genome size benefits become restrictive beyond a certain point, suggesting the presence of a quantifiable genomic optimum. The probability of a success non-native establishment is present to increase from 50% to 100% with genome sizes 5.75 to 42.52 (c-value).

However, ecological impact occurrence peaks at 25% probability and decreases to 0% with genome sizes of 1 and 7.39 (c-value). Animal genome sizes exhibit the potential to be considered as an invasion success and impact proxy alongside previously recognised predictive traits. The adoption of a combined genomic and phenotypic approach to predictive research could provide novel insights and improve the development of effective species management, within and beyond invasion science.

Phylogeny has deduced that modern-day reptiles and birds have a shared common ancestor (which lived 275 million years ago) and reside within a diverse, polymorphic lineage (Griffin et al., 2022). Having evolved from theropod dinosaurs and belonging to diverse diapsid clade of reptiles, bird species are widely recognised as avian reptiles with the remaining reptilian species regarded as non-avian (Brusatte et al., 2015, Griffin et al., 2022). The reoccuring heterogenic pattern discovered between reptiles and birds is a likley result of the phylogenetic relatedness between these two classes. Detection of this pattern indicates how phylogenetic relatedness holds influence over a species invasion potential; thus providing further evidence that the deep evolutionary history of a species should be considered and used to inform INNS management. From warm-blooded birds and cold-blooded reptiles sharing invasion-genome influences, another interpretation to be drawn from the shared genome-invasion associations is that thermoregulation strategy is a potentially unimportant factor in a species’ invasion potential.

Tetrapod genome size variation is exceptional, with salamanders obtaining unusually large genome sizes that far exceed the remaining tetrapod species combined, of most extant animal species, and only similar to the lungfish genome (Table S1) (Knight, 2005, Gregory, 2011). Salamanders exhibit the largest known genome size across the animal kingdom and, as predicted by the LGCH, were expected to have negative associations with invasion success and impacts (Knight, 2005, Gregory, 2011). Contradicting our hypothesis, we found no evidence of a negative genome-size effect on salamander establishment success or impact occurrence. Large-genome salamanders are documented to have slower development, metamorphosis and paedomorphosis, while small-genome salamanders show greater tolerance and adaptability to rapidly fluctuating habitats (Sessions and Larson, 1987, Jockusch, 1997, Gregory, 2002, Litvinchuk et al., 2007, Lertzman-Lepofsky et al., 2019). From all species recorded in RAMA, to those with establishment records, and then those with impact records, salamander genome variation is reduced substantially (Table S1); and so the salamanders with establishment and impact records may not reflect the upper limits of the gigantic genome variation and the associated constraints. While considering the limited power arising from the small number of established salamander species under analysis (n = 12) and with genome compositional information being relatively unknown across taxa, we must acknowledge that theory proposes large genome are often a result of high accumulation of repetitive, non-coding DNA rather than being a measure of genetic content or adaptive capacity (Thomas, 1971, Gregory, 2001, Meyer et al., 2021); and therefore, the size of a genome may not limit a species invasion potential.

Herein, multidirectional genome size effects indicate that the influence on invasion success is both taxon- and invasion stage-dependent. The deviation of effects across classes could reflect the vast range of genome sizes, wherein the genome variation among reptilian, avian and mammalian median genome sizes (2.23, 1.25 and 2.96 c-values, respectfully) are dwarfed by the amphibian genome size (17.82 c-value) (Gregory, 2011). The proposed genomic constraints may only manifest beyond a genome size threshold, notwithstanding our sample size, potentially explaining the postive infleunce between large-genome reptile and avian species with establishment and the negative assocation for anamniote (amphibian) species (Table 1). Due to differing biological requirements, beneficial traits and drivers of invasion are observed to vary among introduction, establishment, spread and impact variables (Theoharides and Dukes, 2007, Divíšek et al., 2018, Gulzar et al., 2024). The countervailing results across our analysis thus demonstrate how the relative importance of traits varies with the element of invasion being considered (i.e. establishment status, ecological and economic impacts). The combination of the taxonomic genome size variation and the change in relative importance of drivers across invasion elements must be considered as explanations for the countervailing results presented.

Our study has been limited by the availability of genome and invasion data for our focal lineages. With prior awareness of genome data scarcity, our global-scale and focal lineages were selected to optimise data availability and reduce bias across invasion science. Mammal INNS, which are among the most thoroughly documented animal taxa, have been inevtiably overrepresented within our economic impact records and this inbalance represenation is likely the cause of the patterns in our economic impact analysis (Diagne et al., 2021). While acknowledging the role that data availability has on our results, our vertebrate-wide data capture a broad and realistic representation of genome data. Invasion research has well established geographic and taxonomic biases, which have resulted in an unbalanced data distrubtion across our lineages (Clark and May, 2002, Hughes et al., 2021). As a result of the biases, low coverage and sample sizes across reptile and amphibian species could distort analyses, which needs to be considered when interpreting our results.

A number of theories have been proposed as explainations to the complexity of successful biological invasions; in which a number of interactive influences beyond individual species traits have been suggested as invasion success and impact drivers (Enders et al., 2020). One proposed driver of invasion success and impact is a species’ demographic resilience. The capacity of an INNS population to persist despite, or recover from, environmental distrubances ensures that their population remains stable and potentially impactful in the non-native region (Capdevila et al., 2020). Theory suggests that species which possess traits which promote increased demographic resilience (high fecundity and fast-life strategies) have a greater likelihood of persisting and establishing within a non-native environment (Rago et al., 2012). A greater understanding of the mechanisms behind a species’ resilience could strenghten INNS management as well as broader speices conservation measures (Pressey et al., 2007). Further determinants of invasion success and impact are propagule pressure and invasion pathways, both influenced by anthropogenic trade and transport. The propagule pressure premise is that larger populations or multple introductions of non-native species will aid in population growth enough to resist or recover from environmental challenges or biotic competition (Lockwood et al., 2005, Vedder et al., 2021). Propagule pressure fluctuates across invasions and is often determined by the invasion pathway.

For example, invasions associated with the pet trade occur through either accidental escapees or one-time purposeful releases; whereas purposeful introductions, in aid of hunting and agriculture purpose, often involve large quantities of non-native species and repeated introduction events (Kraus, 2009, Blackburn et al., 2017, Carpio et al., 2020). The inclusion of traits and factors known to be advantageous in invasion success could determine whether animal genome size is a confounding variable or a legitemate proxy to be incorporated into further predictive invasion research. Inconsistent coverage and insufficant data of propagule pressure nevertheless inhibits the possibilty of the inclusion of this factor in a tetrapod-wide analysis currently. However, a further investigation into how the role of genome size stands in parallel with demographic traits and invasion pathways may validate genome size as a potential invasion proxy and dissolve concerns of confounding variables.

Our study is the first to demonstrate the influence of animal genome size variation across invasion stages and has contributed to predictive trait invasion research by expanding beyond phenotypic perspectives. Evidence is provided of genome size variation being a potential driver of animal invasion establishment success and impact occurrence. We highlight the importance in the adoption of a genetic perspective within predictive invasion science alongside existing phenotypic and precautionary principle approaches, which could lead to the incorporation of genetic traits in assessing future invasion trends and threats. Alongside key phenotypic traits, genetic components of a species can drive the development of proactive management tools such as species profiling and horizon scanning approaches (Shine et al., 2010, Roy et al., 2014, Peyton et al., 2019). The increased abundance and diversity of INNS is inevitable with modern day globalisation (Seebens et al., 2018), and so the enhancement of such proactive invasion research will feed into the development of effective control measures of INNS globally. Future studies, benefiting from increased data availability, could revisit this methodology with greater statistical strength and refine the conclusions drawn here. Further investigations are encouraged to include genome size as a potential proxy for invasion process alongside phenotypic traits in fuller modelling frameworks.

## 4 Methods

### 4.1 Data collection

We assembled a dataset of genome and invasion data derived from the RAMA database (Miall et al., 2026) — a global-scale resource containing species-level data for all four tetrapod classes (Reptilia, Amphibia, Mammalia and Aves). Genome data were sourced from the Animal Genome Database (AGD, n = 1209) (Gregory, 2025) and, when genome size was unavailable from the AGD, from the National Library of Medicine’s Genome database (NLM, n = 1603) (NCBI, 2025). Median genome sizes were calculated when multiple values were provided within sources.

Completeness of genome data among described species was determined from species databases including ‘The Reptile Database’ for reptiles, AVONET for birds, PanTHERIA for mammals and GABiP for amphibians. The genome data completeness for species per taxonomic *class* is as follows: *Reptilia* = 2.75%, *Amphibia* = 5.3%, *Mammalia* = 19.51%, and *Aves* = 16.94% (Jones et al., 2009, Tobias et al., 2022, Miall et al., 2026, Uetz et al., 2026).The median genome sizes among the taxonomic classes (*Reptilia =* 2.2, *Amphibia =* 17.8, *Mammalia =* 3 *and Aves =* 1.2) are significantly different from one another (Table S1; Fig. S1) (Miall et al., 2026). As genome size varies extensively among and within classes (Table S1), we further classify species by thermoregulatory physiology (ectothermy for amphibians and reptiles; endothermy for mammals and birds), egg type (reptiles, birds and mammals are recognised as amniotes; while amphibians are anamniotes) and, lastly, our tetrapods are divided into two groups: salamanders and non-salamanders (hereafter referred to as non-salamanders). This division is justified by the exceptionally large genome size of salamanders (range of 13.9 – 120.57 c-value for salamanders) relative to the rest of tetrapods, including non-salamander amphibians.

Species-level records of non-native establishment, impact occurrence and type were derived from multiple data sources that have compiled these metrics (Table S2; Fig. 4). Establishment records indicate whether the species has established reproducing populations outside of the species’ natural range. The genome data completeness for species with establishment records per taxonomic *class* is as follows: *Reptilia* = 34.38%, *Amphibia* = 59.22%, *Mammalia* = 65.64% and *Aves* = 46.6% (Jones et al., 2009, Tobias et al., 2022, Miall et al., 2026, Uetz et al., 2026). Impact occurrence data indicate whether an INNS has a record of an ecological and/or economic impact globally (Miall et al., 2026).

**Fig. 4.**
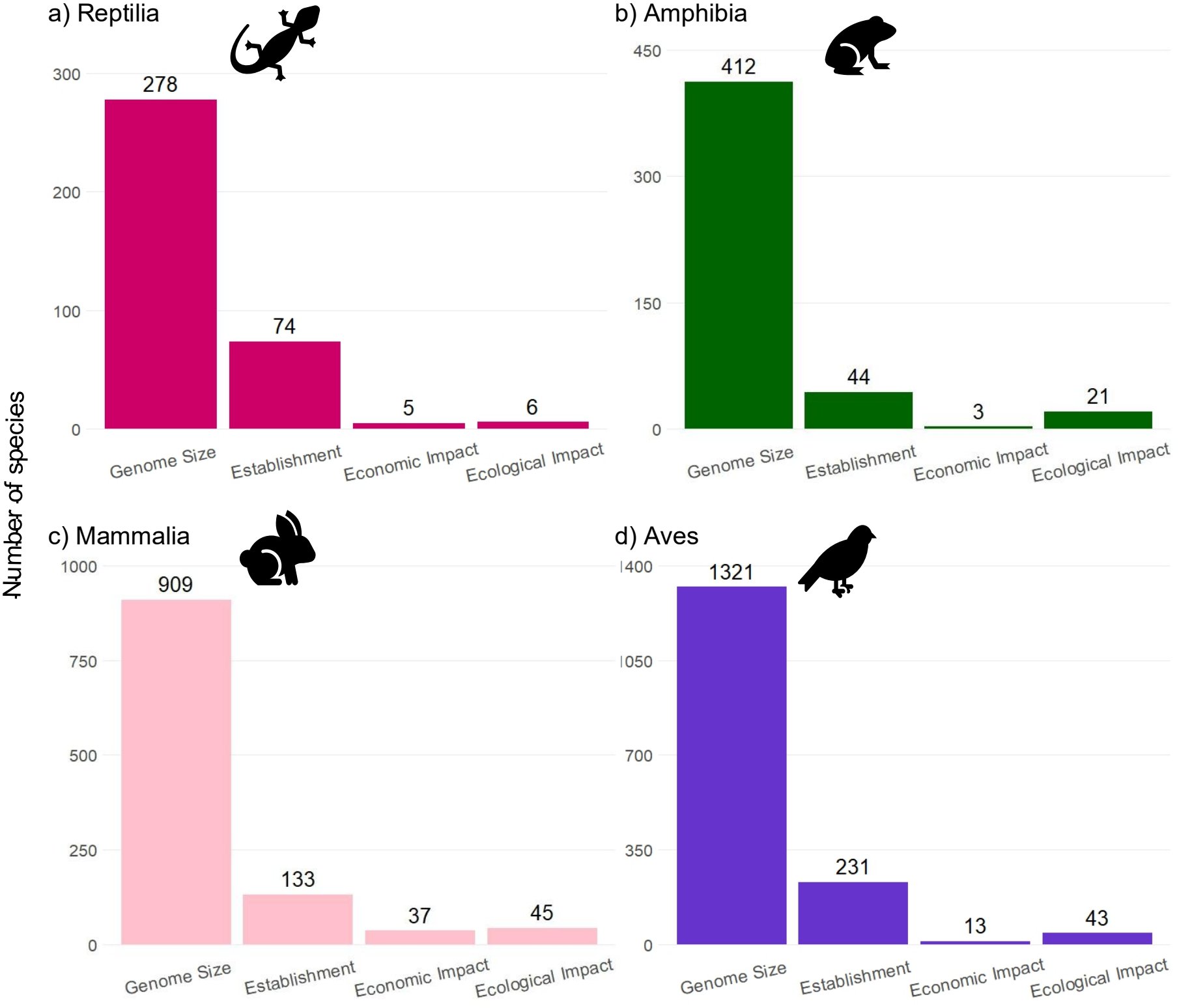
Data availability from the Reptilia, Amphibia, Mammalia and Aves (RAMA). Data distribution from RAMA, with the numbers above each bar presenting sample sizes. The number of species recorded with genome size, establishment success, economic impact and ecological impact occurrence for a) Reptilia, b) Amphibian, c) Mammalia and d) Aves.

### 4.2 Data analysis

All statistical analyses were performed using R version 2025.09.1 (R Core Team, 2025). We implemented phylogenetic linear models and binominal phylogenetic generalised logistic models using the package ‘Phylolm’ (Tung Ho and Ané, 2014). To fit these models, we used the vertebrate phylogenetic tree sourced by TimeTree (Kumar et al., 2022). Due to irregularities in taxonomy between the database and the tree, once aligned, the RAMA database provided data recorded for 2920 species (Fig. 4). The alignment of RAMA to a phylogenetic tree was conducted using ‘Phytools’, ‘dplyr’ and ‘ape’ (Paradis and Schliep, 2019, Wickham et al., 2023, Revell, 2024). Median genome size (c-value) was the core predictor variable across all models. The overall genome size effect was modelled in Phyloglms for establishment success and ecological and economic impact occurrence (Table S3). We further modelled two-way interaction terms between genome size and the following predictor variables across four separate models per response variable: (i) class, (ii) thermoregulation strategy, (iii) egg type and (iv) salamander status (Table S3). Linear and quadratic terms were applied to each model with model fit determined through comparing AIC; quadratic models were selected when the delta AIC was ≥2. Model diagnostics were applied to all models using the ‘DHARMa’ package (Hartig, 2026). Predicted values were manually generated from model coefficients and predictions were calculated by applying linear and quadratic terms spanning the observed genome range.

## References

Allen, W. L., Street, S. E. & Capellini, I. 2017. Fast life history traits promote invasion success in amphibians and reptiles. Ecology letters, 20, 222–230.

Arnqvist, G., Sayadi, A., Immonen, E., Hotzy, C., Rankin, D., Tuda, M., Hjelmen, C. E. & Johnston, J. S. 2015. Genome size correlates with reproductive fitness in seed beetles. Proceedings of the Royal Society B: Biological Sciences, 282, 20151421.

Bennett, M. D. 1987. Variation in genomic form in plants and its ecological implications. New phytologist, 106, 177–200.

Blackburn, T. M., Cassey, P. & Lockwood, J. L. 2009. The role of species traits in the establishment success of exotic birds. Global Change Biology, 15, 2852–2860.

Blackburn, T. M., Scrivens, S. L., Heinrich, S. & Cassey, P. 2017. Patterns of selectivity in introductions of mammal species worldwide. NeoBiota, 33, 33–51.

Bodey, T. W., Cuthbert, R. N., Diagne, C., Marino, C., Turbelin, A., Angulo, E., Fantle-Lepczyk, J., Pincheira-Donoso, D., Courchamp, F. & Hudgins, E. J. 2025. Predicting the global economic costs of biological invasions by tetrapods. Science of the Total Environment, 967, 178425.

Brusatte, S. L., O’connor, J. K. & Jarvis, E. D. 2015. The origin and diversification of birds. Current Biology, 25, R888–R898.

Cang, F. A., Welles, S. R., Wong, J., Ziaee, M. & Dlugosch, K. M. 2024. Genome size variation and evolution during invasive range expansion in an introduced plant. Evolutionary applications, 17, e13624.

Capdevila, P., Stott, I., Beger, M. & Salguero-Gómez, R. 2020. Towards a comparative framework of demographic resilience. Trends in ecology & evolution, 35, 776–786.

Capellini, I., Baker, J., Allen, W. L., Street, S. E. & Venditti, C. 2015. The role of life history traits in mammalian invasion success. Ecology Letters, 18, 1099–1107.

Carpio, A. J., Álvarez, Y., Oteros, J., León, F. & Tortosa, F. S. 2020. Intentional introduction pathways of alien birds and mammals in Latin America. Global Ecology and Conservation, 22, e00949.

Catford, J. A., Smith, A. L., Wragg, P. D., Clark, A. T., Kosmala, M., Cavender-Bares, J., Reich, P. B. & Tilman, D. 2019. Traits linked with species invasiveness and community invasibility vary with time, stage and indicator of invasion in a long-term grassland experiment. Ecology Letters, 22, 593–604.

Clark, J. A. & May, R. M. 2002. Taxonomic bias in conservation research. Science, 297, 191–192.

Cuthbert, R. N., Bodey, T. W., Briski, E., Capellini, I., Dick, J. T., Kourantidou, M., Ricciardi, A. & Pincheira-Donoso, D. 2025. Harnessing traits to predict economic impacts from biological invasions. Trends in Ecology & Evolution, 40, 639–650.

Diagne, C., Leroy, B., Vaissière, A. C., Gozlan, R. E., Roiz, D., Jarić, I., Salles, J. M., Bradshaw, C. J. A. & Courchamp, F. 2021. High and rising economic costs of biological invasions worldwide. Nature, 592, 571–576.

Díez, C. M., Gaut, B. S., Meca, E., Scheinvar, E., Montes-Hernandez, S., Eguiarte, L. E. & Tenaillon, M. I. 2013. Genome size variation in wild and cultivated maize along altitudinal gradients. New Phytologist, 199, 264–276.

Divíšek, J., Chytrý, M., Beckage, B., Gotelli, N. J., Lososová, Z., Pyšek, P., Richardson, D. M. & Molofsky, J. 2018. Similarity of introduced plant species to native ones facilitates naturalization, but differences enhance invasion success. Nature communications, 9, 4631.

Enders, M., Havemann, F., Ruland, F., Bernard-Verdier, M., Catford, J. A., Gómez-Aparicio, L., Haider, S., Heger, T., Kueffer, C., Kühn, I., Meyerson, L. A., Musseau, C., Novoa, A., Ricciardi, A., Sagouis, A., Schittko, C., Strayer, D. L., Vilà, M., Essl, F., Hulme, P. E., Van Kleunen, M., Kumschick, S., Lockwood, J. L., Mabey, A. L., Mcgeoch, M. A., Palma, E., Pyšek, P., Saul, W. C., Yannelli, F. A. & Jeschke, J. M. 2020. A conceptual map of invasion biology: Integrating hypotheses into a consensus network. Global Ecology and Biogeography, 29, 978–991.

Faizullah, L., Morton, J. A., Hersch-Green, E. I., Walczyk, A. M., Leitch, A. R. & Leitch, I. J. 2021. Exploring environmental selection on genome size in angiosperms. Trends in Plant Science, 26, 1039–1049.

García-Fernández, A., Iriondo, J. M., Vallès, J., Orellana, J. & Escudero, A. 2012. Ploidy level and genome size of locally adapted populations of Silene ciliata across an altitudinal gradient. Plant Systematics and Evolution, 298, 139–146.

Gregory, T. R. 2001. Coincidence, coevolution, or causation? DNA content, cell size, and the C-value enigma. Biological reviews, 76, 65–101.

Gregory, T. R. 2002. A bird’s-eye view of the C-value enigma: genome size, cell size, and metabolic rate in the class Aves. Evolution, 56, 121–130.

Gregory, T. R. 2005. Macroevolution and the genome. The evolution of the genome, 680–729.

Gregory, T. R. 2011. The evolution of the genome, Elsevier.

Gregory, T. R. 2025. Animal Genome Size Database.

Greilhuber, J., Dolezel, J., Wendel, J. F. & Leitch, I. 2013. Plant Genome Diversity Volume 2: Physical Structure, Behaviour and Evolution of Plant Genomes, Springer.

Griffin, D. K., Larkin, D. M., O’connor, R. E. & Romanov, M. N. 2022. Dinosaurs: Comparative cytogenomics of their reptile cousins and avian descendants. Animals, 13, 106.

Grime, J. & Mowforth, M. 1982. Variation in genome size—an ecological interpretation. Nature, 299, 151–153.

Gulzar, R., Hamid, M., Hassan, T., Rashid, I. & Khuroo, A. A. 2024. Different sets of traits determine transition of alien species along the invasion continuum. Science of The Total Environment, 912, 169137.

Hartig, F. 2026. DHARMa: Residual Diagnostics for Hierarchical (Multi-Level / Mixed) Regression Models. R package version 0.4.7 ed.

Hughes, A. C., Orr, M. C., Ma, K., Costello, M. J., Waller, J., Provoost, P., Yang, Q., Zhu, C. & Qiao, H. 2021. Sampling biases shape our view of the natural world. Ecography, 44, 1259–1269.

Issei, N., Masaomi, K., Liu, L. & Bei-Wen, Y. 2017. Coordinated changes in mutation and growth rates induced by genome reduction. MBio, 8, e00676–17.

Jockusch, E. L. 1997. An evolutionary correlate of genome size change in plethodontid salamanders. Proceedings of the Royal Society of London. Series B: Biological Sciences, 264, 597–604.

Jones, K. E., Bielby, J., Cardillo, M., Fritz, S. A., O’dell, J., Orme, C. D. L., Safi, K., Sechrest, W., Boakes, E. H. & Carbone, C. 2009. PanTHERIA: a species-level database of life history, ecology, and geography of extant and recently extinct mammals: Ecological Archives E090-184. Ecology, 90, 2648–2648.

Knight, C. A., Molinari, N. A. & Petrov, D. A. 2005. The large genome constraint hypothesis: evolution, ecology and phenotype. Annals of botany, 95, 177–190.

Knight, C. A., Molinari, N.A. And Petrov, D.A., 2005. The large genome constraint hypothesis: evolution, ecology and phenotype. Annals of botany, 95, 177–190.

Kołodziejczyk, J., Fijarczyk, A., Porth, I., Robakowski, P., Vella, N., Vella, A., Kloch, A. & Biedrzycka, A. 2025. Genomic investigations of successful invasions: the picture emerging from recent studies. Biological Reviews, 100, 1396–1418.

Kraaijeveld, K. 2010. Genome size and species diversification. Evolutionary biology, 37, 227–233.

Kraus, F. 2009. Alien reptiles and amphibians: a scientific compendium and analysis, Springer.

Kumar, S., Suleski, M., Craig, J. M., Kasprowicz, A. E., Sanderford, M., Li, M., Stecher, G. & Hedges, S. B. 2022. TimeTree 5: an expanded resource for species divergence times. Molecular biology and evolution, 39, msac174.

Kumschick, S., Bacher, S. & Blackburn, T. M. 2013. What determines the impact of alien birds and mammals in Europe? Biological invasions, 15, 785–797.

Lavergne, S., Muenke, N. J. & Molofsky, J. 2010. Genome size reduction can trigger rapid phenotypic evolution in invasive plants. Annals of Botany, 105, 109–116.

Le Roux, J. 2021. The evolutionary ecology of invasive species, Academic Press.

Lertzman-Lepofsky, G., Mooers, A. Ø. & Greenberg, D. A. 2019. Ecological constraints associated with genome size across salamander lineages. Proceedings of the Royal Society B, 286, 20191780.

Litvinchuk, S. N., Rosanov, J. M. & Borkin, L. J. 2007. Correlations of geographic distribution and temperature of embryonic development with the nuclear DNA content in the Salamandridae (Urodela, Amphibia). Genome, 50, 333–342.

Lockwood, J. L., Cassey, P. & Blackburn, T. 2005. The role of propagule pressure in explaining species invasions. Trends in ecology & evolution, 20, 223–228.

Meyer, A., Schloissnig, S., Franchini, P., Du, K., Woltering, J. M., Irisarri, I., Wong, W. Y., Nowoshilow, S., Kneitz, S. & Kawaguchi, A. 2021. Giant lungfish genome elucidates the conquest of land by vertebrates. Nature, 590, 284–289.

Miall, A., Bodey, T., Cuthbert, R. & Pincheira-Donoso, D. 2026. RAMA: a global genome size database of invasive tetrapod species. bioRxiv, 2026.11.12.766098.

Ncbi. 2025. National Library of Medicine’s Genome database [Online]. Available: https://www.ncbi.nlm.nih.gov/datasets/genome/ [Accessed].

Pagel, M. & Johnstone, R. A. 1992. Variation across species in the size of the nuclear genome supports the junk-DNA explanation for the C-value paradox. Proceedings of the Royal Society of London. Series B: Biological Sciences, 249, 119–124.

Paradis, E. & Schliep, K. 2019. ape 5.0: an environment for modern phylogenetics and evolutionary analyses in R. Bioinformatics, 35, 526–528.

Peyton, J., Martinou, A. F., Pescott, O. L., Demetriou, M., Adriaens, T., Arianoutsou, M., Bazos, I., Bean, C. W., Booy, O. & Botham, M. 2019. Horizon scanning for invasive alien species with the potential to threaten biodiversity and human health on a Mediterranean island. Biological Invasions, 21, 2107–2125.

Phillips, B. 2025. The ecology and evolution of invasive populations, Oxford University Press.

Pressey, R. L., Cabeza, M., Watts, M. E., Cowling, R. M. & Wilson, K. A. 2007. Conservation planning in a changing world. Trends in ecology & evolution, 22, 583–592.

Pyšek, P., Skálová, H., Čuda, J., Guo, W. Y., Suda, J., Doležal, J., Kauzál, O., Lambertini, C., Lučanová, M. & Mandáková, T. 2018. Small genome separates native and invasive populations in an ecologically important cosmopolitan grass. Ecology, 99, 79–90.

R Core Team 2025. R: A Language and Environment for Statistical Computing. Vienna, Austria: R Foundation for Statistical Computing.

Rago, A., While, G. M. & Uller, T. 2012. Introduction pathway and climate trump ecology and life history as predictors of establishment success in alien frogs and toads. Ecology and Evolution, 2, 1437–1445.

Revell, L. J. 2024. phytools 2.0: an updated R ecosystem for phylogenetic comparative methods (and other things). PeerJ, 12, e16505.

Roy, H. E., Peyton, J., Aldridge, D. C., Bantock, T., Blackburn, T. M., Britton, R., Clark, P., Cook, E., Dehnen-Schmutz, K. & Dines, T. 2014. Horizon scanning for invasive alien species with the potential to threaten biodiversity in Great Britain. Global change biology, 20, 3859–3871.

Seebens, H., Blackburn, T. M., Dyer, E. E., Genovesi, P., Hulme, P. E., Jeschke, J. M., Pagad, S., Pyšek, P., Van Kleunen, M., Winter, M. A. & Ansong, M. 2018. Global rise in emerging alien species results from increased accessibility of new source pools. Proceedings of the National Academy of Sciences, 115, E2264–E2273.

Sessions, S. K. & Larson, A. 1987. Developmental correlates of genome size in plethodontid salamanders and their implications for genome evolution. Evolution, 41, 1239–1251.

Shine, C., Kettunen, M., Genovesi, P., Essl, F., Gollasch, S., Rabitsch, W., Scalera, R., Starfinger, U. & Ten Brink, P. 2010. Assessment to support continued development of the EU Strategy to combat invasive alien species. Brussels: Institute for European Environmental Policy.

Soto Gomez, M., Brown, M. J., Pironon, S., Bureš, P., Verde Arregoitia, L. D., Veselý, P., Elliott, T. L., Zedek, F., Pellicer, J., Forest, F. A. & Nic Lughadha, E. 2024. Genome size is positively correlated with extinction risk in herbaceous angiosperms. New Phytologist, 243, 2470–2485.

Theoharides, K. A. & Dukes, J. S. 2007. Plant invasion across space and time: factors affecting nonindigenous species success during four stages of invasion. New phytologist, 176.

Thomas, C., Jr 1971. The genetic organization of chromosomes.

Tobias, J. A., Sheard, C., Pigot, A. L., Devenish, A. J., Yang, J., Sayol, F., Neate-Clegg, M. H., Alioravainen, N., Weeks, T. L. & Barber, R. A. 2022. AVONET: morphological, ecological and geographical data for all birds. Ecology letters, 25, 581–597.

Tung Ho, L. S. & Ané, C. 2014. A linear-time algorithm for Gaussian and non-Gaussian trait evolution models. Systematic biology, 63, 397–408.

Uetz, P., Freed, P., Aguilar, R., Reyes, F., Kudera, J. & Hošek, J. E. 2026. The Reptile Database.

Van Kleunen, M., Weber, E. A. & Fischer, M. 2010. A meta-analysis of trait differences between invasive and non-invasive plant species. Ecology letters, 13, 235–245.

Vedder, D., Leidinger, L. & Sarmento Cabral, J. 2021. Propagule pressure and an invasion syndrome determine invasion success in a plant community model. Ecology and Evolution, 11, 17106–17116.

Vinogradov, A. E. 2003. Selfish DNA is maladaptive: evidence from the plant Red List. Trends in Genetics, 19, 609–614.

Wickham, H., François, R., Henry, L., Müller, K. & Vaughan, D. 2023. dplyr: A grammar of data manipulation.

