## Supplementary Material for "Genome size predicts biological invasion success and impacts in the reptile-bird tetrapod lineage"

Genome supplementary

***Table S1*** *– The range and mean of median genome size (c-value) of all species, established non-native species and invasive non-native species (INNS) in Reptilia, Amphibia, Mammalia and Aves database, separated by taxonomic class. In the case of amphibians in particular, salamanders (Caudata order) are shown separately from non-salamander amphibians (anurans and caecilians) given their exceptionally large genome size.*

| **Taxonomic Class** | **All species** | | **Established non-natives** | | **Impactful INNS** | |
| --- | --- | --- | --- | --- | --- | --- |
|  | **Range** | **Mean** | **Range** | **Mean** | **Range** | **Mean** |
| Reptiles | 1.09 - 5.44 | 2.23 | 1.09 - 5.44 | 2.29 | 1.70 - 2.89 | 2.22 |
| Birds | 0.08 - 2.35 | 1.25 | 0.76 - 2.16 | 1.27 | 0.76 -1.74 | 1.25 |
| Mammalia | 1.63 - 8.40 | 2.96 | 1.74 - 5.58 | 3.1 | 2.11 - 4.90 | 3.11 |
| Amphibia | 0.95 - 120.57 | 17.82 | 1.95 - 50 | 13.2 | 1.95 - 28.79 | 10.21 |
| Amphibian subgroups: |  | | | | | |
| Salamanders | 13.9 – 120.57 | 38.05 | 23.16 - 50 | 33.83 | 27.6 – 28.79 | 28.35 |
| Non-salamander amphibians | 0.95 – 11.8 | 4.49 | 1.95 – 11.39 | 5.22 | 1.95 – 7.66 | 4.92 |

**Table S2** - Invasion science terminology, definitions, associated metrics and data sources used.

| Terminology | Definition | Metric | Data source |
| --- | --- | --- | --- |
| Establishment success | The successful survival and reproduction of a non-native species in its new environment (Soto, 2024) | Binary metric – Establishment records providing evidence of the species being established in non-native ranges. Referred to as establishment success. | GRIIS (Pagad, 2022, Pagad et al., 2018) |
| Economic impact | An IAS impact which directly or indirectly is the cause of a monetary loss. | Binary metric – Whether the species has a recorded cost on InvaCost. | InvaCost – (Diagne et al., 2020) |
| Ecological impact | An IAS impact which has a recorded negative impact on nature; abiotic or biotic components of an ecosystem | Binary metric – Whether the species has a recorded cost to nature across GRIIS and/or GIDIAS. | GRIIS (Pagad, 2018 & 2022). and GIDIAS (Bacher et al., 2025) |

***Table S3*** *– The associations, variables, model types and structure of models used to address study hypotheses for thermoregulation, egg type and salamander status predictor interactions mediating genome size effects on invasion variables.*

| Model response | Fixed effects/predictors | Model type | Purpose |
| --- | --- | --- | --- |
| Establishment success | Log(Median_Genome) | Phyloglm  (method = logistic_MPLE) | Test genome size effect |
|  | Log(Median _Genome) + Log(Median _Genome):Class | Phyloglm  (method = logistic_MPLE) | Test class-specific genome size effect |
|  | Log(Median _Genome) + Log(Median _Genome):Thermoregulation | Phyloglm  (method = logistic_MPLE) | Test thermoregulation-specific genome size effect |
|  | Log(Median_Genome) + Log(Median _Genome):Egg type | Phyloglm  (method = logistic_MPLE) | Test egg type-specific genome size effect |
|  | Log(Median _Genome) + Log(Median_Genome):Salamander status | Phyloglm  (method = logistic_MPLE) | Test salamander-specific genome size effect |
| Ecological impact occurrence | Log(Median_Genome) | Phyloglm (method = logistic_IG10) | Test genome size effect |
|  | Log(Median_Genome) + Log(Median_Genome):Class | Phyloglm (method = logistic_IG10) | Test class-specific genome size effect |
|  | Log(Median_Genome) + Log(Median_Genome):Thermoregulation | Phyloglm (method = logistic_IG10) | Test thermoregulation-specific genome size effect |
|  | Log(Median_Genome) + Log(Median_Genome):Egg type | Phyloglm (method = logistic_IG10) | Test egg type-specific genome size effect |
|  | Log(Median_Genome) + Log(Median_Genome):Salamander status | Phyloglm (method = logistic_IG10) | Test salamander-specific genome size effect |
| Economic impact occurrence | Log(Median_Genome) | Phyloglm (method = logistic_IG10) | Test genome size effect |
|  | Log(Median_Genome) + Log(Median_Genome):Class | Phyloglm (method = logistic_IG10) | Test class-specific genome size effect |
|  | Log(Median_Genome) + Log(Median_Genome):Thermoregulation | Phyloglm (method = logistic_IG10) | Test thermoregulation-specific genome size effect |
|  | Log(Median_Genome) + Log(Median_Genome):Egg type | Phyloglm (method = logistic_IG10) | Test egg type-specific genome size effect |

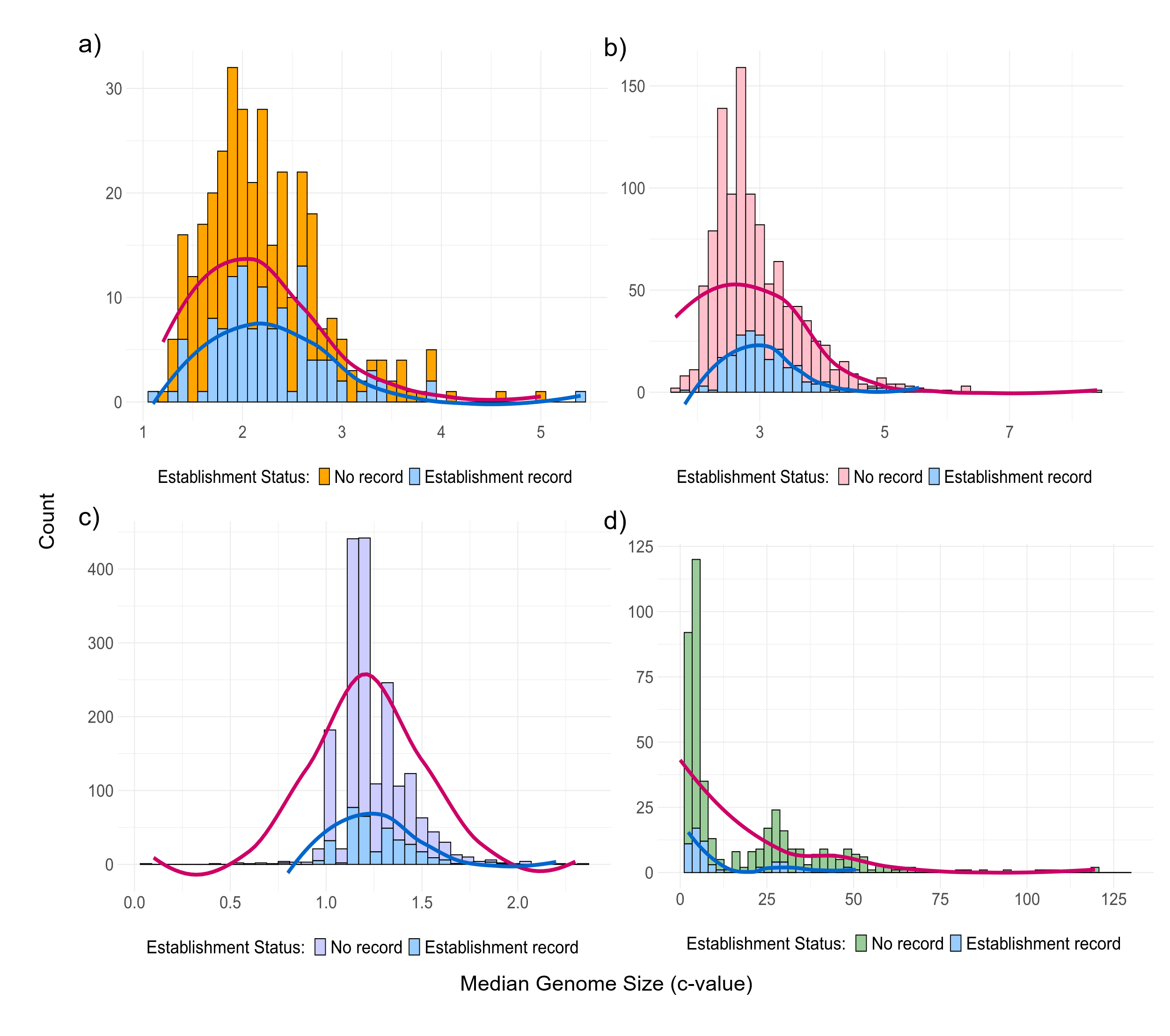

***Figure S1****- Density and distribution of genome sizes (c-value) of non-IAS and IAS across tetrapods classes: Reptilia, Amphibia, Mammalia and Aves, with LOESS curves for both non-IAS (red) and IAS (blue).*

***Table S4*** *– Outputs of DHARMa ‘simulateResiduals’ from phyloglm and phylolm models; including the model response variable and species group as well as assessments of QQ plot fit and deviations .*

| Models | | A value of 0.05 or higher is ideal (2dp) | | | Visuals | |
| --- | --- | --- | --- | --- | --- | --- |
| Response variable | Species group | KS test | Dispersion test | Outlier test | QQ plot | Residuals vs Predicted |
| Establishment success | All | 0.05 | 0.43 | 0.83 | Good fit | No significant deviations |
|  | Class | **<0.01** | 0.22 | 0.68 | Good fit | No significant deviations |
|  | Thermo-regulation | **0.02** | 0.35 | 0.83 | Good fit | No significant deviations |
|  | Egg type | 0.19 | 0.55 | 0.92 | Good fit | No significant deviations |
|  | Salamander | 0.06 | 0.52 | 0.92 | Good fit | No significant deviations |
| Ecological impact occurrence | All | 0.44 | 0.9 | 1 | Good fit | No significant deviations |
|  | Class | 0.44 | 0.74 | 1 | Good fit | No significant deviations |
|  | Thermo-regulation | 0.72 | 0.82 | 1 | Good fit | No significant deviations |
|  | Egg type | 0.72 | 0.82 | 1 | Good fit | No significant deviations |
|  | Salamander | 0.75 | 0.88 | 1 | Good fit | No significant deviations |
| Economic impact occurrence | All | 0.75 | 0.88 | 1 | Good fit | No significant deviations |
|  | Class | 0.09 | 0.45 | 1 | Good fit | No significant deviations |
|  | Thermo-regulation | 0.14 | 0.61 | 1 | Good fit | No significant deviations |
|  | Egg type | 0.15 | 0.57 | 1 | Good fit | No significant deviations |
